# TmBench: Assessing protein language models for predicting protein thermal stability

**DOI:** 10.64898/2026.12.11.772873

**Authors:** Gregory Coolen, Marianne Rooman, Fabrizio Pucci

**Author notes:** These authors contributed equally (Marianne Rooman, Fabrizio Pucci).

## Abstract

Recent advances in protein language models (pLMs) have led to a wide range of methods for predicting protein thermal stability, often reporting remarkably high performance. In this work, we introduce TmBench, a new benchmark dataset designed to rigorously assess the prediction and generalization capabilities of such pLM-based models. TmBench integrates heterogeneous data sources, ranging from proteome-wide thermal proteome profiling to low-throughput differential scanning calorimetry, enabling evaluation across diverse experimental settings. We showed that many state-of-the-art methods, as well as in-house fine-tuned pLM-based models, perform substantially worse under more stringent evaluation protocols. In particular, their performance drops markedly when evaluated on a per-organism basis, highlighting a tendency to predict the organism’s growth temperature rather than the protein’s melting temperature, two biophysical quantities that are only imperfectly correlated. Stress tests based on synthetic data transformations further confirm these findings. Moreover, when evaluated on external datasets containing previously unseen data, performance declines even further, indicating that common cross-validation strategies are insufficient to mitigate such biases. Our results reveal fundamental limitations in current evaluation practices and emphasize the need for more robust benchmarks. TmBench provides a valuable resource for developing next-generation models capable of disentangling organism- and protein-level signals and accurately capturing the determinants of protein thermal stability, ultimately supporting protein engineering efforts aimed at improving protein thermal resistance.

## 1 Introduction

Under physiological conditions, structured proteins adopt their native three-dimensional conformation corresponding to the lowest Gibbs free energy state. However, as temperature increases, thermal fluctuations induce an unfolding transition. The temperature at which this transition occurs, defined as the point where the fractions of folded and unfolded states are equal, is called the melting temperature *T*_*m*_ and is taken as the descriptor of protein thermal stability [1]. Proteins with higher *T*_*m*_ values remain folded and functional under greater thermal stress than those with lower *T*_*m*_ values. The protein sequence largely determines the value of *T*_*m*_. However, the picture is not always so simple. Indeed, ligands, post-translational modifications and environmental conditions can alter thermal stability. Moreover, some proteins do not fold in a single step but rather through multiple transitions, leading to several associated *T*_*m*_ values that can span a wide range.

There are different ways to experimentally measure *T*_*m*_. The most commonly used method is differential scanning calorimetry (DSC). Although relatively time-consuming, it allows precise characterization of thermal transitions and provides information on whether the unfolding follows a simple two-state mechanism or involves higher-order transitions [2]. A more recent approach that enables proteome-wide screening is thermal proteome profiling (TPP), which allows measurement of protein stability across thousands of proteins in parallel, although with lower accuracy compared to DSC [3, 4].

To avoid labor-intensive measurements, computational approaches for predicting *T*_*m*_ have been developed in recent years [5, 6, 7], as well as for estimating *T*_*m*_ changes upon amino acid mutation [8]. These methods can be used for the rational redesign of proteins to achieve higher or lower *T*_*m*_ values, a key challenge in protein engineering. Such redesigned proteins can be optimized for specific biotechnological applications, such as high-temperature industrial biocatalysis [9]. In addition, these approaches can be leveraged to annotate proteins from extremophiles and to improve our understanding of the mechanisms underlying protein adaptation to diverse environmental conditions [10].

More recently, the development of protein language models (pLM) based on transformer architectures, together with the increasing availability of TPP-derived thermal stability data, has enabled the development of pLM-based models for *T*_*m*_ prediction [11, 12, 13, 14, 15, 16, 17, 18, 19], which report strong predictive performance. To rigorously assess their actual predictive power and reveal potential biases, we introduce here TmBench, a newly curated dataset for protein thermal stability, comprising complementary data types derived from TPP and DSC-type experiments. TmBench provides a challenging and realistic evaluation framework, enabling reliable benchmarking and facilitating the development of improved *T*_*m*_ prediction models.

## 2 Context and goals

The majority of pLM-based models designed to predict *T*_*m*_ have been trained and evaluated using TPP data from the Meltome Atlas [3] or using curated derivatives such as the FLIP dataset [20], which provides standardized training/validation/test splits optimized for machine learning applications. However, this approach to assessing model performance presents several critical limitations, which we aim to address in this work:

- TPP data are inherently noisy and often depend on cellular context, which can lead to shifts in *T*_*m*_ values of up to 10°C. For this reason, we also evaluated model performance on newly collected and previously unseen DSC-type data in our benchmark.
- Datasets are often clustered at low sequence identity; for example, FLIP used a maximum of 20% sequence similarity between training and test sets [20]. While this is standard in protein bioinformatics, for *T*_*m*_ it tends to make prediction easier, as it removes homologs with very different thermal properties, whose *T*_*m*_ prediction is as challenging as interesting. Indeed, *T*_*m*_ can be highly sensitive to even minor sequence variations. We therefore constructed difficult-to-predict datasets with DSC-type data of highly similar proteins with very different *T*_*m*_ values.
- Cross-species prediction metrics tend to overestimate accuracy, as models learn differences in amino acid composition between species rather than true thermal stability determinants, as already observed in [21]. To assess this effect, we evaluated prediction performance for all proteins from a given organism for which TPP data are available.

## 3 TmBench dataset curation

We constructed two types of datasets for learning, testing and validation purposes, one with high-throughput TPP data and the other with low-throughput DSC-type data. They are summarized in Tables 1-2, respectively, and are publicly available in our GitHub repository at https://github.com/3BioCompBio/TmBench/.

**Table 1:** TPP data collected in TmBench, with their host organism, organism optimal growth temperature (OGT) in °C, number of proteins with *T*_*m*_ values, and reference article. The last column specifies the datasets included in the internal and external test sets *S*_int_ and *S*_ext_, containing data seen and unseen by the pLM models taken from the literature, respectively.

| Organism | OGT | # entries | Reference | Test |
|---|---|---|---|---|
| *T. thermophilus* | 68° | 904 | [3] | 𝒮<sub>int</sub> |
| *G. stearothermophilus* | 60° | 776 | [3] | - |
| *G. thermoleovorans* | 60° | 1064 | [24] | 𝒮<sub>ext</sub> |
| *P. torridus* | 60° | 908 | [3] | - |
| *T. gondii* | 38° | 1567 | [23] | 𝒮<sub>ext</sub> |
| *E. coli* | 37° | 1832 | [3] | 𝒮<sub>int</sub> |
| *H. sapiens* | 36° | 5666 | [3] | - |
| *B. subtilis* | 34° | 1563 | [3] | - |
| *M. musculus* | 30° | 5906 | [3] | - |
| *S. cerevisiae* | 30° | 1949 | [3] | - |
| *T. cruzi* | 28° | 1279 | [22] | 𝒮<sub>ext</sub> |
| *D. melanogaster* | 25° | 1688 | [3] | - |
| *D. rerio* | 25° | 3595 | [3] | - |
| *A. thaliana* | 22° | 2493 | [3] | 𝒮<sub>int</sub> |
| *C. elegans* | 20° | 3366 | [3] | - |
| *O. antarctica* | 10° | 1352 | [3] | - |
| Total |  | 35908 |  | 9139 |

### 3.1 High-throughput TPP datasets

TPP is a mass spectrometry-based proteomic technique that allows the analysis of protein thermal stability at the proteome scale [3, 4]. It involves heating cells or lysates across a range of temperatures, thereby inducing protein unfolding and aggregation. After heating, the soluble protein fraction is separated from the insoluble fraction, digested into peptides, and analyzed by liquid chromatography–tandem mass spectrometry to identify and quantify the corresponding proteins. As quantification is performed across a range of temperatures, a sigmoidal curve can be fitted to estimate the temperature at which 50% of the proteins are unfolded, defined as *T*_*m*_.

TPP data offer clear advantages, as they enable the estimation of *T*_*m*_ values for thousands of proteins in a single experiment. However, they present important limitations. Indeed, the accuracy of individual measurements can be limited, as *T*_*m*_ values are inferred from fitted curves and may be subject to substantial errors that are not always well quantified. In addition, when experiments are performed in cells, the environment includes ions and biomolecular interactions which can systematically shift the measured values (typically towards higher stability) compared to lysate conditions, which are closer to in vitro measurements. Furthermore, differences in experimental conditions can lead to variability across different measurements of the same proteome. To set up TmBench, we collected TPP datasets from different repositories: in addition to the Meltome Atlas [3], which contains data from the proteomes of 13 organisms, we considered three additional datasets from organisms with OGT = 28° [22], OGT = 38° [23], and OGT = 60° [24], where OGT denotes the optimal growth temperature of the organism. These three additional datasets were used as fully independent evaluation datasets (Table 1).

The train–test split of this dataset collection, reported in the last column of Table 1, is performed at the organism level without any type of clustering. The internal test set, *S*_int_, comprises TPP data from the Meltome Atlas for three organisms with markedly different optimal growth temperatures (OGTs: 22°C, 37°C, and 68°C), on which some of the pLM models were trained. In contrast, the external test set, *S*_ext_, consists of three datasets not used in the training of any of the pLM models, also spanning a wide range of OGTs (28°C, 38°C, and 60°C).

### 3.2 Low-throughput DSC-type datasets

The standard way to measure *T*_*m*_ values is by DSC, in which the change in heat capacity (*C*_*p*_) at constant pressure is recorded as a function of temperature. In the case of proteins that fold according to a two-state transition model, the peak of this curve corresponds to *T*_*m*_. Other biophysical methods based on calorimetric or fluorescence measurements are also available but are less frequently employed; for simplicity, we group them all under DSC-type methods. These data are undoubtedly more accurate and precise than TPP data, with errors on the order of 1°C. However, their acquisition is costly and time-consuming, and consequently only few data are available, which limits the training of large-scale models. However, they can be very useful for testing model accuracy.

We collected DSC-type data to be used exclusively as test data. As shown in Table 2, they consist of four sets of *T*_*m*_ values taken from:

**Table 2:** DSC-type datasets curated in TmBench, with the number of proteins they contain, the range of their *T*_*m*_ values, and the reference articles.

| Dataset | # entries | *T<sub>m</sub>* range | Reference |
|---|---|---|---|
| SCooP_DB | 246 | [35-148°C] | [5] |
| NanoMelt_DB | 723 | [27-98°C] | [25] |
| CSP_DB | 98 | [40-86°C] | - |
| PETase_DB | 232 | [25-94°C] | [27] |
| Total | 1299 | [25-148°C] |  |

- The SCooP_DB dataset of 246 monomeric proteins [5];
- The NanoMelt_DB set of 723 nanobodies [25];
- Wild-type and mutant proteins from the Cold Shock Protein family, named CSP_DB, known to be a particularly difficult family for *T*_*m*_ prediction as a pair of mutations can modify the *T*_*m*_ by up to 23 °C [26];
- Proteins from the PETase family, an enzyme that degrades polyethylene terephthalate (PET), whose thermal engineering is of central importance in biotechnology [27].

### 4 Benchmarked and baseline models

We benchmarked the pLM-based approaches listed in Table 3 on TmBench. These build on different pretrained pLMs, including ProtT5-XL, ProtBERT, and ESM2-650M. Some use the pLM embeddings as input features for downstream *T*_*m*_ predictors, possibly combined with additional inputs, whereas others fine-tune the models using parameter-efficient strategies, in which most pretrained weights are frozen and a trainable prediction head is added on top of the encoder.

**Table 3:** pLM-based models benchmarked on TmBench, with their size, the pretrained pLM, the dataset on which they are fine-tuned, the input information and reference. The models reported as trained on the Meltome Atlas [3] are not always trained on the full dataset; some are trained on subsets such as FLIP [20] or Meltome \*S*_int_. “C/L” means cell or lysate, which may lead to shifts in *T*_*m*_ values [11], and “Seq” means the amino acid sequence. The models are described in Supplementary Section A1.

| Model | Size (M) | Pretrained Model | Fine-tuning | Input | Reference |
|---|---|---|---|---|---|
| PRIME | 650 | ESM2-650M | OGT | Seq | [14] |
| TemStaPro | 1200 | ProtT5_XL | OGT | Seq | [13] |
| PPTStab | 420 | protBERT | Meltome | Seq | [18] |
| DeepSTABp | 1200 | ProtT5_XL | Meltome | Seq, OGT, C/L | [11] |
| TemBERTure | 420 | protBERT-BFD | Meltome/ OGT | Seq | [12] |
| ThermoFormer | 650 | ESM2-650M | Meltome/ OGT | Seq | [15] |
| TmProt | 650 | ESM2-650M | Meltome/ ProTherm | Seq | [17] |
| FINE_650M | 650 | ESM2-650M | Meltome | Seq | [30] |
| FINE_3B | 3000 | ESM2-3B | Meltome | Seq | [30] |

Most models are trained on TPP data from the Meltome Atlas [3] or curated subsets thereof. Some approaches additionally leverage OGT annotations, comprising nearly 100 million entries [28], to substantially expand the training data. This is motivated by the well-established linear relationship between OGT and *T*_*m*_, with *T*_*m*_ always exceeding OGT [29]. Two models, TemStaPro [13] and PRIME [14], are trained solely on OGT data, whereas TmProt [17] supplements TPP data with some DSC-type data. Detailed descriptions of all methods, including their architectures and training datasets, are provided in Supplementary Section S1.1.

We further compared the performance of these models against simple baselines. The first baseline predicts *T*_*m*_ from the OGT of the source organism and the amino acid composition of the protein, with parameters fitted on the training set (Meltome \ *S*_int_). In this set, Gln content shows the strongest anti-correlation with *T*_*m*_, consistent with the known reduced stability of Gln residues at high temperatures. We therefore constructed a minimal prediction model that combines OGT with Gln frequency 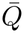 :

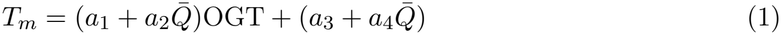

with the parameters *a*_*i*_ (*i*=1,… 4) identified to minimize the RMSE between predicted and experimental *T*_*m*_ values on the Meltome \*S*_int_ dataset. This baseline predictor is referred to as Baseline(OGT/Q).

The second baseline predictor, called Baseline(SeqId), assigns to each query protein the *T*_*m*_ of the sequence in the training set Meltome \*S*_int_ with the highest sequence identity to it. This is a nearest-neighbor predictor with no learned parameters.

## 5 Results

### 5.1 Assessing experimental data

We started by evaluating the level of noise in high-throughput TPP data, on which all pLM-based models were trained. For that purpose, we compared TPP data from the Meltome Atlas [3] with that from [24] on the two organisms *S. cerevisiae* and *E. coli* for which *T*_*m*_ values are available in both collections. The root mean square deviation between the measured *T*_*m*_ values is 6.6°C for *S. cerevisiae* and 8.1°C for *E. coli*. This quantifies the intrinsic experimental noise and the dependence of TPP measurements on experimental conditions, and suggests a value of about 7°C as an empirical bound on model performance when tested on TPP data. Notably, for complex organisms such as humans, Meltome experiments were conducted across multiple cell types, and a subset of proteins showed cell-type-specific shifts in *T*_*m*_ [3].

DSC-type measurements are generally considered as highly accurate and substantially more precise than TPP-derived measurements. Nevertheless, experimental and analysis-related factors, such as temperature calibration, baseline construction, and scan conditions, introduce uncertainties on the order of 1°C under controlled conditions, and potentially larger in heterogeneous datasets [31, 32, 33].

### 5.2 Assessing pLM-based models on TPP data

We assessed all pLM-based methods listed in Table 3 on TPP data collected in TmBench (Table 1). Table 4 reports the Pearson correlation coefficient *r* between predicted and experimental *T*_*m*_ values, together with the normalized root mean square error (nRMSE), defined as the RMSE divided by the standard deviation of the experimental values. We used *S*_int_ and *S*_ext_ as test sets, containing TPP data from the Meltome Atlas and from external sources, respectively, and computed performance either per organism and then averaged, or on the data pooled across all organisms. More details on the performances are given in Supplementary Tables S1 and S2.

**Table 4:**
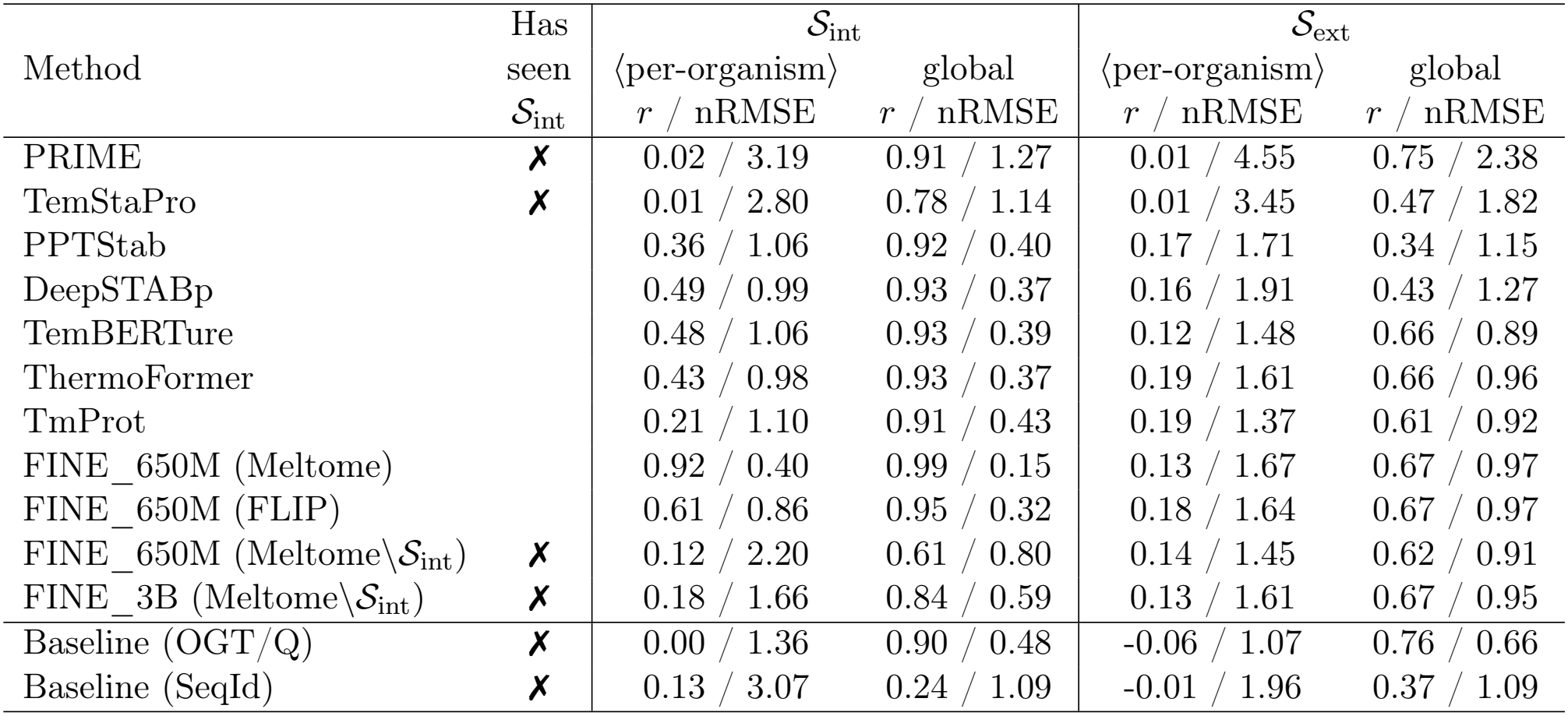
Performance of the models listed in Table 3 on the test sets *S*_int_ and *S*_ext_, corresponding to subsets included in and excluded from the Meltome Atlas, respectively. The first two models are trained on OGT data. The other models, except for the second baseline model (which is untrained), are trained on the Meltome Atlas or subsets thereof; methods whose training sets include *S*_int_ are indicated in the second column. The training sets of the FINE models are specified in parentheses. The baseline models are defined in Eq. (1) and the text that follows. The values reported in the “ ⟨per-organism⟩ “ columns report averages over the three organisms in *S*_int_ and *S*_ext_, respectively, and the “global” columns report values computed over all proteins from the three organisms considered jointly. Further details are provided in Supplementary Tables S1 and S2.

| Method | Has seen 𝒮<sub>int</sub> | 𝒮<sub>int</sub> |  | 𝒮<sub>ext</sub> |  |
|  |  | ⟨per-organism⟩ | global | ⟨per-organism⟩ | global |
|  |  | *r* / nRMSE | *r* / nRMSE | *r* / nRMSE | *r* / nRMSE |
|---|---|---|---|---|---|
| PRIME | ✗ | 0.02 / 3.19 | 0.91 / 1.27 | 0.01 / 4.55 | 0.75 / 2.38 |
| TemStaPro | ✗ | 0.01 / 2.80 | 0.78 / 1.14 | 0.01 / 3.45 | 0.47 / 1.82 |
| PPTStab |  | 0.36 / 1.06 | 0.92 / 0.40 | 0.17 / 1.71 | 0.34 / 1.15 |
| DeepSTABp |  | 0.49 / 0.99 | 0.93 / 0.37 | 0.16 / 1.91 | 0.43 / 1.27 |
| TemBERTure |  | 0.48 / 1.06 | 0.93 / 0.39 | 0.12 / 1.48 | 0.66 / 0.89 |
| ThermoFormer |  | 0.43 / 0.98 | 0.93 / 0.37 | 0.19 / 1.61 | 0.66 / 0.96 |
| TmProt |  | 0.21 / 1.10 | 0.91 / 0.43 | 0.19 / 1.37 | 0.61 / 0.92 |
| FINE_650M (Meltome) |  | 0.92 / 0.40 | 0.99 / 0.15 | 0.13 / 1.67 | 0.67 / 0.97 |
| FINE_650M (FLIP) |  | 0.61 / 0.86 | 0.95 / 0.32 | 0.18 / 1.64 | 0.67 / 0.97 |
| FINE_650M (Meltome\𝒮<sub>int</sub>) | ✗ | 0.12 / 2.20 | 0.61 / 0.80 | 0.14 / 1.45 | 0.62 / 0.91 |
| FINE_3B (Meltome\𝒮<sub>int</sub>) | ✗ | 0.18 / 1.66 | 0.84 / 0.59 | 0.13 / 1.61 | 0.67 / 0.95 |
| Baseline (OGT/Q) | ✗ | 0.00 / 1.36 | 0.90 / 0.48 | -0.06 / 1.07 | 0.76 / 0.66 |
| Baseline (SeqId) | ✗ | 0.13 / 3.07 | 0.24 / 1.09 | -0.01 / 1.96 | 0.37 / 1.09 |

On the set *S*_int_ ⊂ Meltome, which comprises TPP data from three organisms, most models perform rather well when all proteins are considered jointly (“global” column in Table 4), irrespective of their host organism, with Pearson correlations above *r* = 0.9 for most methods. This is expected, as many of the models are trained on the Meltome Atlas or its derivatives, so their performance is assessed in an almost direct validation setting. Notably, the two models trained exclusively on OGT values and not exposed to Meltome data, PRIME [14] and TemStaPro [13], perform on par with the other models (PRIME) and slightly worse (TemStaPro), respectively. This indicates that, on this test, OGT alone already provides a strong predictive signal.

When evaluated on *S*_int_ on a per-organism basis (“ ⟨per-organism⟩ “ column in Table 4), all methods show reduced correlations: they drop to near zero for the OGT predictors PRIME and TemStaPro, and to between *r* = 0.4 and 0.6 for most *T*_*m*_ predictors. Only our in-house model FINE_650M, fine-tuned on the Meltome Atlas, maintains *r* = 0.9. This degradation, illustrated in Fig 1.a, suggests that most models primarily capture organism-level signals such as OGT, rather than intrinsic determinants of protein thermal stability. The *T*_*m*_ prediction models nevertheless appear to capture some thermal stability signal, as they outperform the OGT predictors. It is important to note that the *S*_int_ test set is largely seen during training, and that the per-organism performance drop is more severe when *S*_int_ is excluded from the training set than when it is included. This raises some doubts about whether the models truly capture generalizable determinants of thermal stability.

**Figure 1:**
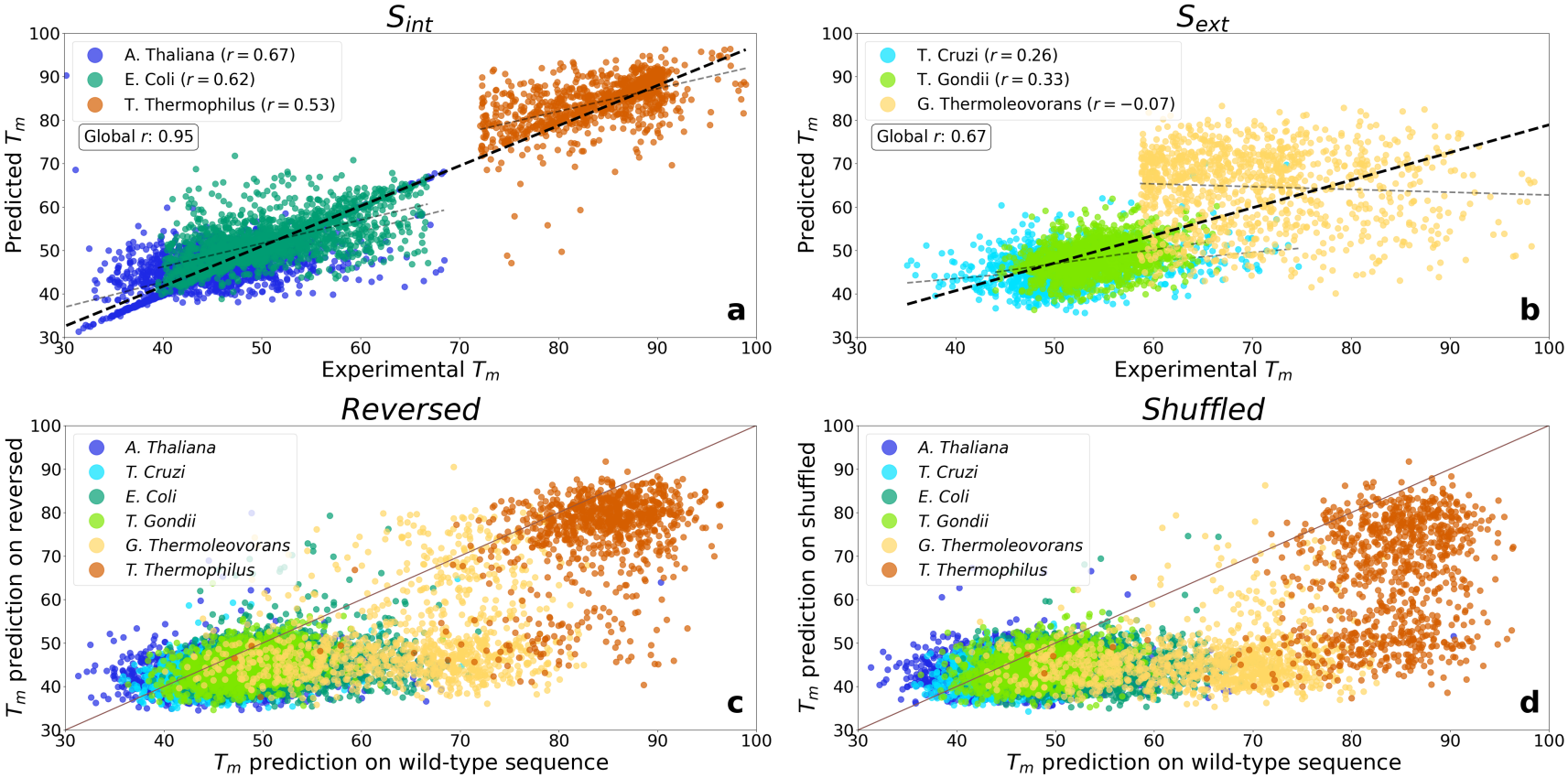
Comparison beween experimental *T*_*m*_ data and predicted *T*_*m*_ values on wild-type and synthetic sequences using the FINE_650M(FLIP) model. (a-b) Predicted *T*_*m*_ values on the *S*_int_ dataset (a) and on *S*_ext_ (b) as a function of the experimental *T*_*m*_ values. The Pearson correlation coefficient *r* on each organism separately is given in the upper left corner, and the global *r* value, in the frame just below. (c-d) Predicted *T*_*m*_ values on reversed sequences from *S*_int_ ∪ *S*_ext_ (a) and shuffled sequences from the same set (b) as a function of the wild-type ones. The color code per organism is the same in the four figures.

This observation motivates a closer comparison of the FINE_650M model under different training regimes: (i) training on the full Meltome Atlas, (ii) training on a subset thereof that includes data from *S*_int_ (i.e., the FLIP split [20], and (iii) training on a subset fully blind to *S*_int_. The pronounced decline in performance across these scenarios, observed in Table 4, indicates that the model relies heavily on memorization, with limited capacity for generalization.

As expected from the observations above, performance also drops when evaluated on the external dataset *S*_ext_, which contains data not seen by any of the models. When considering all organisms jointly, correlations decrease from approximately 0.9 to about 0.5–0.6, and fall below 0.2 when evaluated on a per-organism basis, as illustrated in Fig 1.b. The nRMSE increases by approximately a factor of two to three. These results confirm that the models are strongly biased toward their training data and struggle to generalize beyond it. Notably, the 3B-parameter FINE_3B model, trained on the Meltome Atlas excluding *S*_int_, tends to generalize better than the corresponding 650M-parameter FINE_650M model, likely because the number of training epochs is better suited to the size of the larger model, thereby helping to prevent overfitting (see Supplementary Section S1.2).

To mitigate biases, models typically perform clustering of the Meltome dataset at varying sequence identity thresholds, followed by a train–test split. However, it is well known that this strategy does not always prevent bias toward the training set, even when strict cross-validation is applied. In addition, certain low clustering thresholds, such as the 20% threshold used in FLIP [20], are not necessarily the most appropriate choice: such thresholds remove homologous proteins that can exhibit substantially different thermal stability properties, for which evaluating model performance would be particularly challenging. Indeed, proteins sharing high sequence identity can still display markedly different *T*_*m*_. In summary, a stricter cutoff threshold does not necessarily imply a more rigorous assessment. This aspect is discussed in detail in Supplementary Section S2.

We computed two simple baseline models for comparison purposes (Section 4). Baseline(SeqId) is untrained and based solely on sequence identity: the *T*_*m*_ of a query protein is taken to be that of the training-set protein exhibiting the highest sequence identity. This method exhibits relatively weak correlation values and high nRMSE values, particularly for thermostable proteins, which are underrepresented in the dataset. As a result, their closest homologs are often mesophilic proteins, likely to have lower *T*_*m*_ values, as seen in Supplementary Table S1.

The other baseline model, Baseline(OGT/Q), relies on organism-level OGT and glutamine frequency, as defined in Eq. 1, with only four parameters identified on the Meltome Atlas excluding *S*_int_. Indeed, glutamine frequency shows a negative correlation with *T*_*m*_, consistent with its susceptibility to temperature-dependent chemical degradation. In addition, OGT correlates well with *T*_*m*_ [29], and emerges as a strong *T*_*m*_ predictor when evaluated across different organisms, substantially outperforming sequence identity-based approaches. While this baseline model provides a strong predictive signal and match or even outperform other evaluated models when applied to proteins from different organisms, it is not always applicable in practice. Indeed, not all proteins have a host organism and thus an OGT, especially in protein design settings where organism-level information may be unavailable or irrelevant.

### 5.3 Evaluation on synthetic TPP-derived data

To further analyze the predictions, we generated synthetic protein sequences and benchmarked all predictors on these artificially constructed datasets. These synthetic sequences are designed as negative controls: they preserve simple low-level properties of real proteins, such as amino acid composition, while disrupting biologically meaningful sequence organization. This allows us to test whether the predictors rely on true sequence-dependent signals or instead learn simple biases in terms of residue frequencies, protein length, or organism-specific features. Robust models should generally exhibit a degradation in performance on these artificial inputs, whereas stable performance would indicate reliance on spurious correlations rather than on intrinsic determinants of protein thermal stability.

We generated three artificial datasets from the joint sets *S*_int_ ∪ *S*_ext_: one is obtained by reversing the order of the original sequences (“Reversed”), another by randomly shuffling the sequences while preserving their amino acid composition (“Shuffled”), and a third by retaining only the first 100 residues of each sequence (“Truncated”). Note that the thermal properties of these synthetic sequences are unknown. We expect that many of these sequences do not fold or have lower *T*_*m*_ values than the wild-type, while some might have higher *T*_*m*_ values.

We first computed the Pearson correlation and nRMSE between the *T*_*m*_ values predicted on each synthetic dataset and the experimental *T*_*m*_ values of the corresponding wild-type sequences. Performance degraded on all synthetic datasets: the average nRMSE across methods increased by approximately 14%, 33%, and 50% for the truncated, reversed, and shuffled sequences, respectively, with correlations decreasing accordingly (Supplementary Table S3). The magnitude of this degradation, however, was smaller than expected. Truncation led to only a mild drop in correlation of about 0.1. Reversal reduced correlation by 0.1–0.2, even though reversed sequences are not expected to adopt the same fold as their wild-type counterparts. Most strikingly, shuffled sequences, for which correlation should severely drop because sequence order is destroyed, still yielded correlations of approximately 0.5–0.6 with experimental values. Taken together, these results suggest that, despite their large number of parameters, the tested models rely too heavily on amino acid composition and capture little of the true determinants of thermal stability, such as specific residue–residue interactions [34].

This result is further supported by comparing the predicted *T*_*m*_ values between wild-type and perturbed sequences: the Pearson correlation and nRMSE values between predicted *T*_*m*_ values are similar to those computed between experimental and predicted *T*_*m*_ values (Supplementary Table S4). This corroborates that the predictors we evaluated have a difficult time differentiating highly different sequences sharing the same amino acid composition.

To analyze this point in more detail, we computed the mean change in predicted *T*_*m*_ values on wild-type and synthetic sequences, ⟨Δ*T*_*m*_⟩, for each organism separately and all together. As shown in Table 5 and Figure 1c-d, ⟨Δ*T*_*m*_⟩ is positive for shuffled and reversed sequences, for all organisms, which means that such synthetic sequences have, on the average, a lower predicted *T*_*m*_ value than the wild-type sequence from which they were obtained. This result holds for all prediction models tested (Supplementary Table S5). This degradation is an interesting result. Shuffling or reversing a wild-type sequence is expected to yield few foldable and stable proteins, and lower *T*_*m*_ values correspond to lower stability. The models’ predictions reflect this expectation, and the effect grows with the strength of the perturbation, from reversed to shuffled sequences. This ordering is consistent with how much local structure each perturbation preserves: reversed sequences retain the same local neighborhoods but in reverse order, and shuffled sequences generally preserve none.

**Table 5:** Mean difference in *T*_*m*_ between wild-type and perturbed sequences, Δ*T*_*m*_, predicted by the FINE_650M(FLIP) model. The OGT of the different organisms are specified in parentheses; the 3 organisms above the horizontal line are part of *S*_int_, and those under the line, of *S*_ext_. Results obtained with other prediction models are given in Supplementary Table S5.

| Organism | ⟨Δ*T<sub>m</sub>*⟩ |  |  |
|  | Truncated | Reversed | Shuffled |
|---|---|---|---|
| *A. Thaliana* (22 °C) | -3.01 °C | 3.00 °C | 2.34 °C |
| *E. Coli* (37 °C) | -1.00 °C | 7.02 °C | 7.97 °C |
| *T. Thermophilus* (68 °C) | 4.53 °C | 8.93 °C | 18.54 °C |
| *T. Gondii* (38 °C) | -2.30 °C | 3.46 °C | 3.60 °C |
| *T. Cruzi* (28 °C) | -3.60 °C | 2.94 °C | 2.80 °C |
| *G. Thermoleovorans* (60 °C) | 4.67 °C | 13.73 °C | 18.75 °C |
| Global (all organisms) | -0.93 °C | 5.71 °C | 7.26 °C |

Moreover, the ⟨Δ*T*_*m*_⟩ values are highly dependent on the organism : proteins from thermophilic organisms undergo a much larger ⟨Δ*T*_*m*_⟩ as those from mesophiles and psychrophiles, as clearly visible in Table 5 and Figures 1c-d. This can be explained by the fact that protein sequences optimized for thermal resistance lose their ability to form thermostabilizing interactions upon reversal or shuffling, an effect that is weaker for sequences from colder organisms, which are less thermally optimized.

In contrast, for truncated sequences, ⟨Δ*T*_*m*_⟩ is negative for sequences from psychrophiles and mesophiles, and positive for sequences from thermophiles (Table 5 and Supplementary Table S5). This suggests that the models learn opposing effects: small proteins have, on average, higher thermal resistance, which tends to yield negative ⟨Δ*T*_*m*_⟩ values, whereas the loss of local sequence environment tends to yield positive ⟨Δ*T*_*m*_⟩ values, especially for proteins from thermophiles.

These results support our conclusion that, despite the dominant influence of amino acid composition, pLMs also capture some features that are informative about thermal properties - albeit very imperfectly. Whether these additional features encode the organism’s OGT, the protein’s thermostability, or both is difficult to disentangle, as these properties are tightly intertwined.

### 5.4 Assessing pLM-based models on DSC-type data

As a final test, we benchmarked the pLM-based models on test sets containing DSC-type data (Table 2), which can be viewed as the most interesting sets. Indeed, with the exception of TmProt [17], none of the models have been trained on DSC-type data, making it a fully external evaluation set. Moreover, DSC-type measurements are generally less noisy and more accurate than TPP data. This benchmark is also more challenging than the TPP-based one: OGT correlates with *T*_*m*_ in SCooP_DB and CSP_DB (*r* = 0.65 and 0.32, respectively), but shows essentially no correlation in NanoMelt_DB and PETase_DB, which mainly contain engineered proteins. These test sets are therefore well suited for disentangling intrinsic *T*_*m*_ prediction from organism-level OGT prediction.

Method performance on each DSC subset is reported individually in Supplementary Table S6, and the correlations and nRMSE averaged over datasets are shown in Figure 2. Overall, the results indicate modest performance, with methods achieving an average correlation of approximately 0.3–0.4 across the four subsets. Performance is better on SCooP_DB and CSP_DB, where correlations range from 0.4 to 0.6. In contrast, it drops substantially on datasets where organism-level signals such as OGT do not play a role such as NanoMelt_DB and PETase_DB. The nRMSE follows a similar trend. Notably, the OGT-focused predictors PRIME and TemStaPro exhibit particularly high nRMSE values, suggesting that they completely fail to capture intrinsic determinants of protein thermal stability.

**Figure 2:**
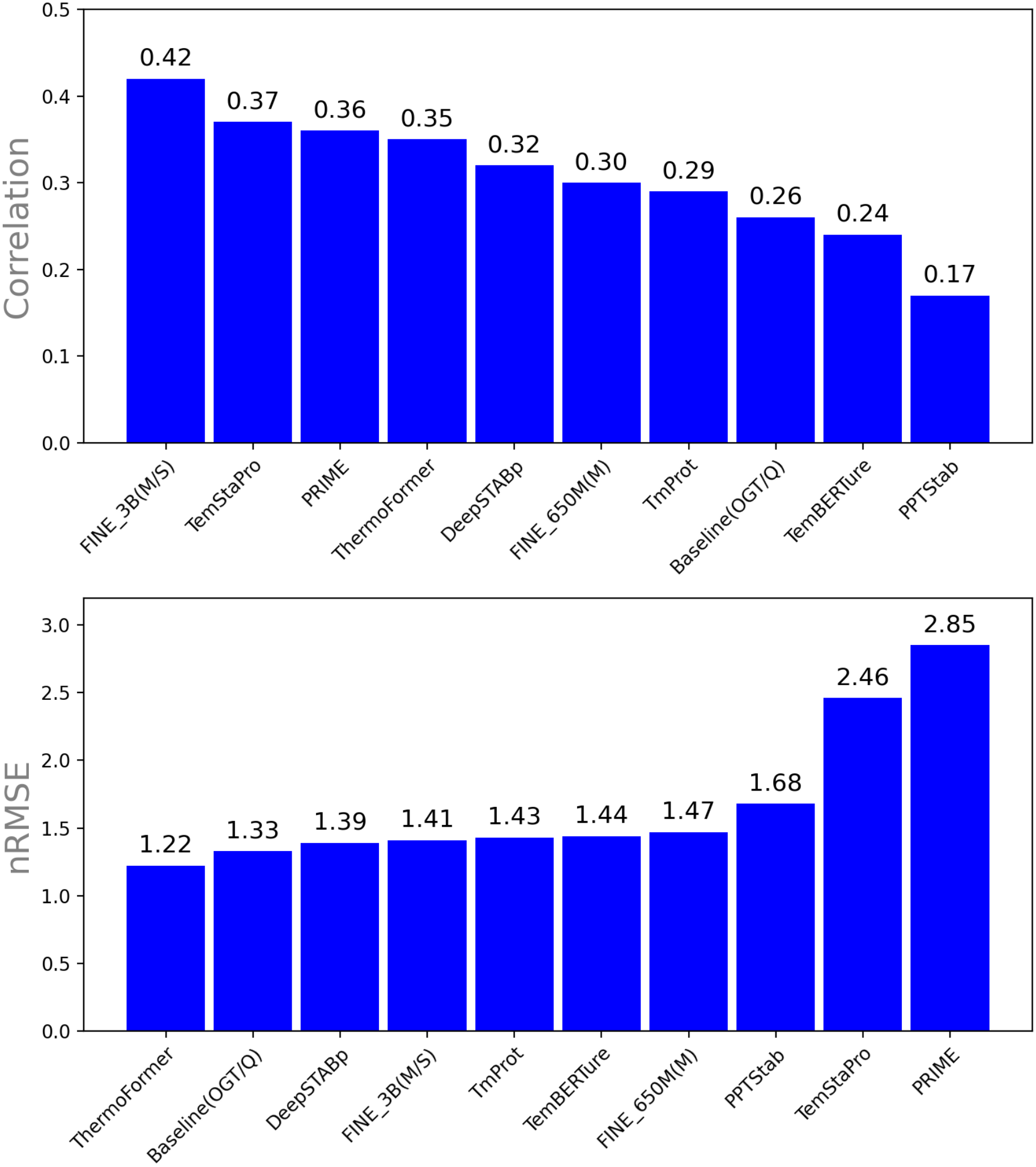
Performance of the benchmarked methods in terms of Pearson correlation and nRMSE between predicted and experimental *T*_*m*_ values, averaged over the four DSC-type datasets listed in Table 2. M stands for Meltome while M/S stands for Meltome \ *S*_int_. The results per dataset are given in Supplementary Table S6.

The baseline model based on sequence identity, Baseline(SeqId), shows very low performance. In contrast, the baseline based on OGT and glutamine content, Baseline(OGT/Q), achieves surprisingly low nRMSE values despite its weak correlation, and ranks among the top-performing methods.

The best-performing method appears to be FINE_3B, which achieves the highest correlation while maintaining a relatively low nRMSE, and ThermoFormer, which achieves the lowest nRMSE and a good correlation.

The reported performance of the benchmarked methods across these challenging DSC-type benchmarks suggests that most models struggle to capture signals beyond simple organism-level correlations and do not generalize sufficiently to be of practical utility in protein design applications. Indeed, when considering the unnormalized RMSE of the top models across the four analyzed subsets, the values still range between approximately 15 and 20 °C, which is substantially worse than the few-degree errors claimed by some models in their original publications.

## 6 Discussion

Although most pLM-based *T*_*m*_ predictors claim impressive accuracy, our analysis shows that their actual performance remains limited: simple baselines with few parameters achieve performance comparable to that of complex approaches with up to billions of parameters on external test sets. Performance nevertheless remains significant when different organisms are considered together, but drops to at most 0.2 in Pearson correlation within a single organism, on average, indicating that the models predominantly predict OGT, with only a small contribution from *T*_*m*_ prediction.

In what follows, we outline the main sources of error that should be addressed to improve performance:

- Despite reporting strong performance in cross validation, all tested pLM-based models tend to exhibit a high bias toward the Meltome Atlas [3] training dataset. Generalization is a key property of machine learning models, and greater attention should be devoted to it during model development, although we acknowledge the inherent difficulty of achieving robust generalization using TPP data.
- While predicting the OGT of the host species is simpler and can be done by leveraging a large number of annotated sequences, predicting protein *T*_*m*_ values is considerably more challenging. This limitation is particularly evident when evaluating predictions within the same organism or on engineered proteins, where the OGT is constant or absent, respectively. In such cases, transfer learning-based models often show reduced performance highlighting their limited ability to generalize. Improving *T*_*m*_ prediction thus requires reducing this dependency and separating organism-level effects from *T*_*m*_ data.
- TPP-derived *T*_*m*_ measurements are substantially noisier than DSC-type data, although the latter remain sensitive to experimental conditions. The associated standard errors are estimated to be approximately 7°C and 1°C for both data types. In principle, the increased availability of DSC-type data should facilitate more accurate evaluation of *T*_*m*_ predictors. We therefore encourage the community to adopt such data as an external benchmark, as done in this study.

## Data availability

The code and data to reproduce the benchmark results are publicly available at https://github.com/3BioCompBio/TmBench.

### Key Points

- TmBench is a new benchmark for protein melting temperature (*T*_*m*_) prediction. It combines noisy, high-throughput thermal proteome profiling (TPP) data from 16 organisms with an additionnal 1,299 proteins annotated with more accurate DSC-type measurements that no model was trained on, including nanobodies, PETases and CSP mutants.
- State-of-the-art pLM-based *T*_*m*_ predictors mostly learn the organism’s optimal growth temperature (OGT), not protein-level stability. Their Pearson *r* drops from about 0.9 across organisms (data seen during training) to at most about 0.2 within a single organism (unseen data).
- The models generalize poorly beyond the Meltome Atlas. A 4-parameter baseline using OGT and glutamine content matches or beats billion-parameter models (across organisms), and RMSE on DSC-type data stays around 15–20 °C.

