## Supplementary Material for "TmBench: Assessing protein language models for predicting protein thermal stability"

[1]Computational Biology and Bioinformatics, Université Libre de Bruxelles, 1050 Brussels, Belgium
[2]Interuniversity Institute of Bioinformatics in Brussels, 1050 Brussels, Belgium
[*]Corresponding author: Fabrizio.Pucci@ulb.be


December 11, 2026

#### Contents



**S1 Benchmark details** **S2**
- S1.1 Model descriptions . . . S2
- S1.2 pLM methods’ performance on TPP data . . . S5
- S1.3 pLM methods’ performance on synthetic TPP-derived data . . . S6
- S1.4 pLM methods’ performance on DSC-type data . . . S8

**S2 Thermal stability and sequence identity** **S9**

### S1 Benchmark details

#### S1.1 Model descriptions

##### DeepSTABp

The DeepSTABp [1] architecture consists of four neural network blocks. The first block is a pretrained transformer (ProtTrans-XL) that generates a pLM embedding of the input protein sequence. The second and third blocks are small multilayer perceptrons (MLPs) that encode the input OGT and the experimental conditions (lysate/cell) of the TPP experiment, respectively. The resulting embeddings are concatenated and fed into a final MLP to predict protein $T_m$. The training dataset is derived from the Meltome Atlas, where they recompute the $T_m$ values by fitting the protein melting curves themselves.
Code is available at https://github.com/CSBiology/deepStabP.

##### TemStaPro

TemStaPro [2] uses protein sequence embeddings derived from a pre-trained pLM (ProtT5-XL) as input to feed-forward neural network classifiers that map the embeddings to stability predictions. More specifically, the MLP classifiers output the probability that a protein remains stable above specific temperature thresholds in the 40–80°C range. The model is trained on approximately one million protein sequences annotated with OGT and does not use the Meltome training set. Note that, as TemStaPro only predicts labels corresponding to temperature ranges, we estimated the predicted temperature as the mean of both bounds. In the case of conflict between left and right-hand label ranges of the TemStaPro prediction (see original paper), we considered the mean between both labels (i.e., the mean of both means). Finally, for the “$\leq 40$” and “$\geq 80$” labels, we considered 30°C and 90°C, respectively.
Code is available at https://github.com/ievapudz/TemStaPro

##### TemBERTure

TemBERTure [3] uses the ProtBERT-BFD framework as its base pLM, with lightweight bottleneck adapter layers inserted between transformer layers. It employs a transfer learning approach in which the model is first trained on TemBERTureDB, a dataset obtained by augmenting the Meltome Atlas with proteins of unknown $T_m$ but known OGT, followed by clustering to reduce redundancy. The weights of this initial model are then used to initialize the final model for $T_m$ prediction, which retains the same architecture but is trained on the Meltome Atlas. The authors report three models trained with different random seeds; in this work, we used the mean of their three predictions.
Code is available at https://github.com/ibmm-unibe-ch/TemBERTure

##### PRIME

PRIME [4] uses the ESM2-650M model as its base architecture. It is initialized with pretrained weights and augmented with two transformer-based modules: one for OGT prediction and another for masked language modeling (MLM). In this work, we focused on the OGT prediction component. The model is trained on a large OGT dataset comprising approximately 96 million

proteins, annotated using the Engqvist dataset [5]. Notably, although PRIME is designed to predict OGT, the authors report transfer learning results for $T_m$ prediction, including on the Meltome-derived FLIP dataset, where they claim excellent performance.
Code is available at https://github.com/ai4protein/Pro-Prime

##### ThermoFormer

ThermoFormer [6] is a transformer-based model that shares some similarities with PRIME. It consists of an ESM2-650M backbone, followed by an attention-based pooling layer that aggregates residue-level representations into a sequence-level embedding. The architecture also includes a sequence decoder for MLM pretraining and a predictor for OGT. It is pretrained on a large-scale OGT prediction task using approximately 96 million protein sequences with known OGT [5], jointly with MLM pretraining. In addition, ThermoFormer proposes a dedicated module for $T_m$ prediction. In this work, we used the results obtained with this module, which is fine-tuned on Meltome-derived datasets. During fine-tuning, the sequence decoder is removed, and the model is adapted to the $T_m$ prediction task.
Code is available at https://github.com/mingchen-li/ThermoFormer

##### PPTStab

PPTStab [7] employs a relatively simple architecture in which protein sequence embeddings are generated with the ProtBERT transformer model, and used as input to downstream predictors for $T_m$ estimation. In particular, the authors explore both an MLP regressor and an artificial neural network (ANN) with four dense hidden layers. The model is trained on the Meltome Atlas dataset, which is clustered at 40% sequence identity to reduce redundancy. Training is performed using a standard regression loss and the final prediction is obtained by averaging the outputs of the MLP and ANN models.
Code is available at https://github.com/raghavagps/pptstab/

##### TmProt

Although the manuscript describing the method is not yet available, the TmProt web server [8] is accessible. It employs an ESM2-650M architecture that is fine-tuned using a parameter-efficient fine-tuning approach, in which the pretrained weights are kept frozen and low-rank adaptation matrices are trained to predict the output $T_m$. The training dataset consists of approximately 45,000 proteins with known $T_m$, combining data from the Meltome Atlas and additional DSC-type $T_m$ entries from the ProTherm database [9].
Code is available at https://huggingface.co/spaces/loschmidt/tmprot

##### FINE models

We fine-tuned several ESM2_650M-based models following the method and code of [10]. We employed parameter-efficient fine-tuning (PEFT) techniques to maintain information accumulated during pretraining while also avoiding overfitting. We used low rank adaptation, a PEFT technique that allows lighter weight updates. An additional single prediction head is added on top of the last encoder layer, enabling the $T_m$ regression task. Models were trained during 20 epochs; complete fine-tuning of the ESM series models took between 8 and 48 hours depending on the specific model and dataset size, all performed on a single NVIDIA RTX 6000 Ada GPU. The code used for finetuning and running the trained models is available at https://github.com/RSchmirler/data-repo_plm-finetune-eval/tree/main/notebooks/finetune.

##### Unsuccessful evaluation of predictors

We also attempted to evaluate additional predictors, but without success. These predictors either had their web servers down at the time of submission, or their GitHub repositories were incomplete and could not be run, or lacked the basic information required for execution. These are DeepTM [11], ESMStabP [12], and EsmTemp [13].

#### S1.2 pLM methods' performance on TPP data

| Method | *T. thermophilus* | *E. coli* | *A. thaliana* | ⟨per-organism⟩ | global |
|---|---|---|---|---|---|
| | $r$ / nRMSE | $r$ / nRMSE | $r$ / nRMSE | $r$ / nRMSE | $r$ / nRMSE |
| | Trained on data (partially) including $\mathcal{S}_{\text{int}}$ | | | | |
| PPTStab | 0.44 / 1.17 | 0.37 / 0.98 | 0.29 / 1.05 | 0.36 / 1.06 | 0.92 / 0.40 |
| DeepSTABp | 0.52 / 1.14 | 0.42 / 0.96 | 0.53 / 0.88 | 0.49 / 0.99 | 0.93 / 0.37 |
| TemBERTure | 0.39 / 1.33 | 0.56 / 0.95 | 0.49 / 0.90 | 0.48 / 1.06 | 0.93 / 0.39 |
| ThermoFormer | 0.24 / 1.12 | 0.52 / 0.97 | 0.53 / 0.86 | 0.43 / 0.98 | 0.93 / 0.37 |
| TmProt | 0.23 / 1.10 | 0.23 / 1.10 | 0.16 / 1.12 | 0.21 / 1.10 | 0.91 / 0.43 |
| FINE_650M (Meltome) | 0.89 / 0.46 | 0.92 / 0.40 | 0.94 / 0.33 | 0.92 / 0.40 | 0.99 / 0.15 |
| FINE_650M (FLIP) | 0.53 / 0.96 | 0.62 / 0.85 | 0.67 / 0.77 | 0.61 / 0.86 | 0.95 / 0.32 |
| | Trained on data disjoint from $\mathcal{S}_{\text{int}}$ | | | | |
| PRIME | 0.03 / 3.01 | -0.01 / 2.66 | 0.05 / 3.91 | 0.02 / 3.19 | 0.91 / 1.27 |
| TemStaPro | -0.01 / 2.17 | 0.04 / 3.47 | -0.01 / 2.76 | 0.01 / 2.80 | 0.78 / 1.14 |
| FINE_650M (Meltome$\backslash\mathcal{S}_{\text{int}}$) | 0.14 / 3.07 | 0.06 / 2.18 | 0.16 / 1.37 | 0.12 / 2.20 | 0.61 / 0.80 |
| FINE_3B (Meltome$\backslash\mathcal{S}_{\text{int}}$) | 0.20 / 2.48 | 0.12 / 1.33 | 0.21 / 1.16 | 0.18 / 1.66 | 0.84 / 0.43 |
| Baseline (OGT/Q) | 0.10 / 1.11 | -0.05 / 1.11 | -0.04 / 1.02 | 0.00 / 1.08 | 0.90 / 0.48 |
| Baseline (SeqID) | 0.11 / 5.37 | 0.13 / 1.98 | 0.14 / 1.85 | 0.13 / 3.07 | 0.24 / 1.09 |

Table S1. Performance of the models listed in Table 3 of the main text on the test set $\mathcal{S}_{\text{int}}$ that is part of the Meltome Atlas. The first six models are trained on the Meltome Atlas or subsets thereof which at least partly contain $\mathcal{S}_{\text{int}}$. The next two models are trained on OGT data. The training sets of the FINE models are specified in parentheses. The baseline models are defined in Eq. (1) of the main text and below; the Baseline (SeqID) method is untrained. The values reported in the “⟨per-organism⟩” columns report averages over the organisms in the dataset, and the “global” columns report values computed over all proteins from the three organisms considered jointly.

| Method | *G. thermoleovorans* | *T. cruzi* | *T. gondii* | ⟨per-organism⟩ | global |
|---|---|---|---|---|---|
| | $r$ / nRMSE | $r$ / nRMSE | $r$ / nRMSE | $r$ / nRMSE | $r$ / nRMSE |
| PRIME | -0.07 / 2.05 | 0.06 / 4.88 | 0.03 / 6.74 | 0.01 / 4.56 | 0.75 / 2.38 |
| TemStaPro | 0.01 / 1.87 | 0.05 / 3.56 | -0.02 / 4.92 | 0.01 / 3.45 | 0.47 / 1.82 |
| PPTStab | 0.12 / 2.11 | 0.16 / 1.41 | 0.23 / 1.61 | 0.17 / 1.71 | 0.34 / 1.15 |
| DeepSTABp | 0.06 / 2.33 | 0.17 / 1.52 | 0.26 / 1.89 | 0.16 / 1.91 | 0.43 / 1.27 |
| TemBERTure | -0.06 / 1.50 | 0.19 / 1.32 | 0.24 / 1.62 | 0.12 / 1.48 | 0.66 / 0.89 |
| ThermoFormer | -0.06 / 1.58 | 0.26 / 1.38 | 0.37 / 1.87 | 0.19 / 1.61 | 0.66 / 0.96 |
| TmProt | 0.08 / 1.68 | 0.18 / 1.22 | 0.32 / 1.22 | 0.19 / 1.37 | 0.61 / 0.92 |
| FINE_650M (Meltome) | -0.06 / 1.54 | 0.27 / 1.47 | 0.19 / 1.99 | 0.13 / 1.67 | 0.67 / 0.97 |
| FINE_650M (FLIP) | -0.07 / 1.57 | 0.26 / 1.46 | 0.33 / 1.9 | 0.18 / 1.64 | 0.67 / 0.97 |
| FINE_650M (Meltome$\backslash\mathcal{S}_{\text{int}}$) | -0.07 / 1.59 | 0.24 / 1.21 | 0.23 / 1.55 | 0.14 / 1.45 | 0.62 / 0.91 |
| FINE_3B (Meltome$\backslash\mathcal{S}_{\text{int}}$) | -0.10 / 1.53 | 0.23 / 1.45 | 0.27 / 1.85 | 0.13 / 1.61 | 0.67 / 0.95 |
| Baseline(OGT/Q) | -0.13 / 1.11 | -0.12 / 1.10 | 0.07 / 1.00 | -0.06 / 1.10 | 0.76 / 0.66 |
| Baseline(SeqID) | -0.18 / 2.20 | 0.13 / 1.68 | 0.02 / 2.00 | -0.01 / 1.96 | 0.37 / 1.09 |

Table S2. Performance of the models listed in Table 3 of the main text on the test set $\mathcal{S}_{\text{ext}}$ that is not part of the Meltome Atlas. See legend to Table S1 for details.

#### S1.3 pLM methods' performance on synthetic TPP-derived data

| Method | $\mathcal{S}_{\text{int}} \cup \mathcal{S}_{\text{ext}}$ | Reversed | Shuffled | Truncated |
|---|---|---|---|---|
| | $r$ / nRMSE | $r$ / nRMSE | $r$ / nRMSE | $r$ / nRMSE |
| PRIME | 0.84 / 1.62 | 0.58 / 2.18 | 0.36 / 2.43 | 0.73 / 1.82 |
| TemStaPro | 0.68 / 1.34 | 0.48 / 1.54 | 0.30 / 1.63 | 0.39 / 1.42 |
| PPTStab | 0.77 / 0.67 | 0.65 / 0.78 | 0.58 / 0.87 | 0.66 / 0.76 |
| DeepSTABp | 0.76 / 0.71 | 0.68 / 0.90 | 0.52 / 1.01 | 0.72 / 0.70 |
| TemBERTure | 0.84 / 0.56 | 0.72 / 0.77 | 0.64 / 0.92 | 0.76 / 0.66 |
| ThermoFormer | 0.84 / 0.57 | 0.74 / 0.82 | 0.67 / 0.92 | 0.76 / 0.65 |
| TmProt | 0.82 / 0.59 | 0.70 / 0.74 | 0.58 / 0.86 | 0.74 / 0.67 |
| FINE_650M (Meltome) | 0.89 / 0.50 | 0.70 / 0.86 | 0.59 / 0.99 | 0.74 / 0.68 |
| FINE_650M (FLIP) | 0.85 / 0.56 | 0.71 / 0.92 | 0.60 / 1.07 | 0.74 / 0.68 |
| FINE_650M (Meltome$\backslash\mathcal{S}_{\text{int}}$) | 0.59 / 0.82 | 0.49 / 0.97 | 0.30 / 1.05 | 0.48 / 0.90 |
| FINE_3B (Meltome$\backslash\mathcal{S}_{\text{int}}$) | 0.76 / 0.69 | 0.58 / 1.02 | 0.34 / 1.13 | 0.64 / 0.79 |

Table S3. Comparison of the Pearson correlation $r$ and the nRMSE between experimental and predicted $T_m$ values on the test set $\mathcal{S}_{\text{int}} \cup \mathcal{S}_{\text{ext}}$ and on synthetic data obtained by reversing, shuffling and truncating the test-set sequences, for all models listed in Table 3 from the main text; $r$ and nRMSE are computed over all proteins from the six test-set organisms considered jointly.

| Method | Reverse | Shuffled | Truncated |
|---|---|---|---|
| | $r$ / nRMSE | $r$ / nRMSE | $r$ / nRMSE |
| PRIME | 0.65 / 0.89 | 0.40 / 1.14 | 0.84 / 0.57 |
| TemStaPro | 0.54 / 1.22 | 0.35 / 1.45 | 0.57 / 1.16 |
| PPTStab | 0.76 / 0.72 | 0.71 / 0.72 | 0.80 / 0.69 |
| DeepSTAbp | 0.71 / 0.81 | 0.54 / 0.91 | 0.82 / 0.59 |
| TemBERTure | 0.82 / 0.63 | 0.70 / 0.84 | 0.88 / 0.54 |
| ThermoFormer | 0.85 / 0.61 | 0.77 / 0.75 | 0.88 / 0.50 |
| TmProt | 0.85 / 0.53 | 0.71 / 0.73 | 0.89 / 0.47 |
| FINE_650M (Meltome) | 0.77 / 0.71 | 0.63 / 0.88 | 0.81 / 0.59 |
| FINE_650M (FLIP) | 0.80 / 0.75 | 0.68 / 0.93 | 0.84 / 0.54 |
| FINE_650M (Meltome$\backslash\mathcal{S}_{\text{int}}$) | 0.44 / 1.06 | 0.25 / 1.12 | 0.62 / 0.83 |
| FINE_3B (Meltome$\backslash\mathcal{S}_{\text{int}}$) | 0.59 / 0.95 | 0.34 / 1.09 | 0.77 / 0.65 |

Table S4. Pearson correlation $r$ and nRMSE between predicted $T_m$ values on the wild-type sequences from $\mathcal{S}_{\text{int}} \cup \mathcal{S}_{\text{ext}}$ and synthetic sequences obtained by reversing, shuffling and truncating the wild-type sequences, for all models listed in Table 3 from the main text; $r$ and nRMSE are computed over all proteins from the six test-set organisms considered jointly.

| Method | | $\langle \Delta T_m \rangle$ | |
|---|---|---|---|
| | Truncated | Reversed | Shuffled |
| PRIME | 2.33 | 6.76 | 9.86 |
| PPTStab | -2.88 | -1.77 | 1.16 |
| DeepSTABp | -1.08 | 3.08 | 3.52 |
| TemBERTure | -2.41 | 2.77 | 4.88 |
| ThermoFormer | -1.63 | 3.52 | 4.81 |
| TmProt | -1.40 | 1.05 | 1.96 |
| FINE_650M (Meltome) | -1.25 | 3.93 | 5.33 |
| FINE_650M (FLIP) | -0.93 | 5.71 | 7.26 |
| FINE_650M (Meltome$\backslash \mathcal{S}_{\text{int}}$) | 1.41 | 4.82 | 4.93 |
| FINE_3B (Meltome$\backslash \mathcal{S}_{\text{int}}$) | -0.70 | 4.88 | 5.23 |

Table S5. Mean difference in $T_m$ between wild-type and perturbed sequences, $\Delta T_m$, predicted by the models listed in Table 3 from the main text, for all organisms of $S_{int}$ and $S_{ext}$ together. Positive values mean that the perturbed sequences have lower predicted $T_m$ values than the wild-type.

#### S1.4 pLM methods' performance on DSC-type data

| Method | SCooP_DB | NanoMelt_DB | CSP_DB | PETase_DB |
|---|---|---|---|---|
| | $r$ / nRMSE | $r$ / nRMSE | $r$ / nRMSE | $r$ / nRMSE |
| PRIME | 0.61 / 1.96 | 0.10 / 3.11 | 0.54 / 3.39 | 0.18 / 2.95 |
| TemStaPro | 0.61 / 1.68 | 0.00 / 3.63 | 0.78 / 1.94 | 0.10 / 2.59 |
| PPTStab | 0.46 / 1.20 | -0.08 / 1.65 | 0.06 / 2.48 | 0.23 / 1.40 |
| DeepSTABp | 0.56 / 1.15 | 0.02 / 1.59 | 0.63 / 1.51 | 0.08 / 1.30 |
| TemBERTure | 0.49 / 1.10 | 0.02 / 1.66 | 0.33 / 1.94 | 0.14 / 1.07 |
| ThermoFormer | 0.55 / 1.14 | 0.10 / 1.67 | 0.60 / 0.82 | 0.17 / 1.24 |
| TmProt | 0.66 / 1.08 | -0.06 / 1.60 | 0.38 / 1.88 | 0.17 / 1.16 |
| FINE_650M (Meltome) | 0.56 / 1.09 | -0.03 / 1.78 | 0.47 / 1.97 | 0.22 / 1.03 |
| FINE_650M (FLIP) | 0.59 / 1.11 | -0.07 / 1.39 | 0.27 / 1.75 | 0.16 / 1.14 |
| FINE_650M (Meltome$\backslash\mathcal{S}_{\text{int}}$) | 0.39 / 1.20 | -0.14 / 1.77 | 0.19 / 2.22 | 0.10 / 1.20 |
| FINE_3B (Meltome$\backslash\mathcal{S}_{\text{int}}$) | 0.58 / 1.12 | 0.34 / 1.41 | 0.53 / 1.96 | 0.23 / 1.13 |
| Baseline (OGT/Q) | 0.66 / 1.00 | 0.13 / 1.64 | 0.33 / 1.66 | -0.09 / 1.03 |
| Baseline (SeqId) | 0.13 / 1.39 | 0.13 / 3.05 | N/A / 2.72 | 0.04 / 1.41 |

Table S6. Performance of the models listed in Table 3 of the main text trained on the Meltome Atlas or subsets thereof and tested on the DSC-type $T_m$ datasets listed in Table 2 of the main text.

### S2 Thermal stability and sequence identity

To assess the extent to which proteins with similar sequences exhibit similar thermal stability, we computed the absolute difference between the experimental $T_m$ values of proteins in the test set ($S_{\text{int}} \cup S_{\text{ext}}$) and those of their most similar counterparts in the training set (Meltome$\backslash \mathcal{S}_{\text{int}}$), stratified by sequence identity bins. The results, shown in Figure B1, indicate that substantial differences in thermal stability can arise across all levels of sequence identity. Although this variability is expected at low sequence identity, it persists even at high sequence identity. Proteins within the same family may thus display divergent thermal properties, likely reflecting adaptation to different environmental conditions, while preserving some level of sequence similarity due to shared structural and functional constraints.

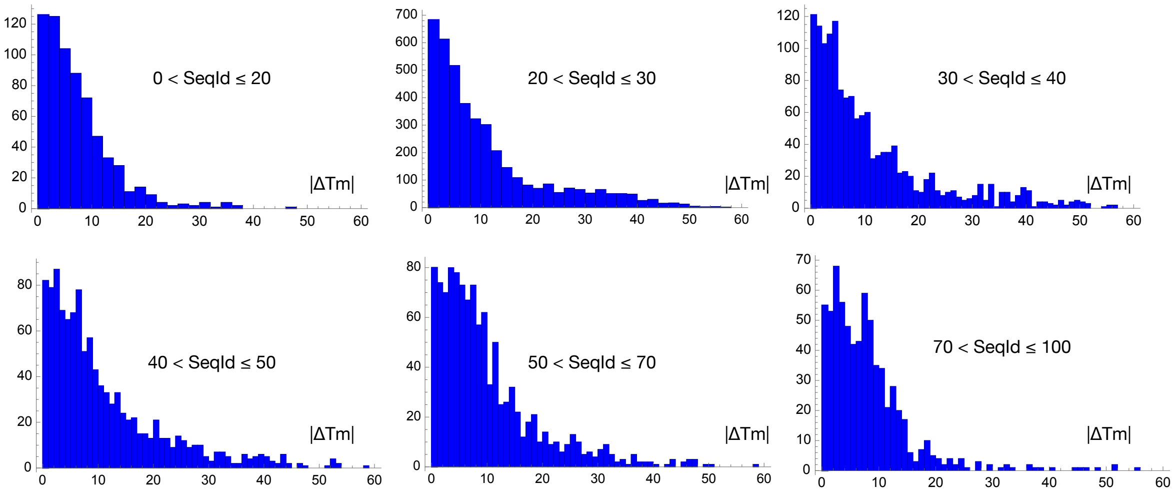


Figure B1. Distribution of $|\Delta T_m|$, defined as the absolute difference between the experimental $T_m$ values of proteins in $S_{\text{int}}$ and $S_{\text{ext}}$ and those of their closest matches in the training set (Meltome Atlas excluding $\mathcal{S}_{\text{int}}$), based on highest sequence identity. Sequence identity is grouped into six non-overlapping bins.

[9] Rahul Nikam, Abhishek Kulandaisamy, K Harini, Divya Sharma, and M Michael Gromiha. ProThermDB: thermodynamic database for proteins and mutants revisited after 15 years. *Nucleic acids research*, 49(D1):D420–D424, 2021.

[10] Robert Schmirler, Michael Heinzinger, and Burkhard Rost. Fine-tuning protein language models boosts predictions across diverse tasks. *Nature Communications*, 15(1):7407, 2024.

[11] Mengyu Li, Hongzhao Wang, Zhenwu Yang, Longgui Zhang, and Yushan Zhu. DeepTMÒ: A deep learning algorithm for prediction of melting temperature of thermophilic proteins directly from sequences. *Computational and Structural Biotechnology Journal*, 21:5544–5560, 2023.

[12] Marcus Ramos, Robert L Jernigan, and Mesih Kilinc. ESMStabP: A regression model for protein thermostability prediction. *bioRxiv*, 2025.

[13] Adam Sułek, Jakub Jończyk, Patryk Orzechowski, Ahmed Abdeen Hamed, and Marek Wodziński. Esmtemp-transfer learning approach for predicting protein thermostability. In *International Conference on Computational Science*, pages 187–194. Springer, 2024.
